# Stem cell-derived Autonomic Neurons Attenuate Intrinsic Contraction Rate of Cardiomyocytes *In Vitro*

**DOI:** 10.64898/2026.12.03.771147

**Authors:** William Gregory Terrell, Alex Ropars, Muhammad Arslan Tayyab, Tracy A Hookway

## Abstract

Recent reports of co-cultured stem cell derived cardiomyocytes (CM) with autonomic neurons (AN) have demonstrated upregulated cardiac ion channels, cardiac Ca^2+^ transporters, and significant modulation of cardiac contraction rate. However, differentiation protocols with varied resulting efficiencies, inconsistent observation timepoints and mismatched co-culture durations make the data difficult to generalize. Therefore, the goal of this work was to improve the differentiation efficiency of stem cell derived autonomic neurons (iPSC-ANs) by optimizing the *in vivo*-inspired developmental cues retinoic acid for caudalization and BMP-4 to stimulate autonomic character. The resulting AN populations were then utilized in a cardiac tissue model over the course of 28 days The differentiated iPSC-AN population exhibited abundant markers for neuronal and autonomic identification (>55% Phox2B+, >58% NF+, and 42% Sox10+). ANs in co-culture with CMs migrated into ganglion-like spheroids and after 2 weeks projected to contracting CM foci. CMs co-cultured with ANs had a significantly reduced average intrinsic contraction rate of 31 beats per minute compared to 55 beats per minute in the matched CM monocultures. Consistent attenuated rate in CMs co-cultured with ANs suggests that stem cell derived ANs can impart functional changes *in vitro*. Together, this work highlights a reliable protocol for iPSC-AN derivation and results of neurocardiac *in vitro* models with intermediate timepoints. These fundamental observations of CM contraction in AN co-culture can support the pursuit of more complex neural-cardiac multicellular models *in vitro*.

## 1. INTRODUCTION

The autonomic nervous system is a subdivision of the peripheral nervous system that innervates and regulates the function of visceral organs [(11)]. The activation of sympathetic neurons (SNs) prompts energy mobilization during stress, while activation of parasympathetic neurons (PSNs) coordinates energy conservation and reparative pathways [(11)]. The dynamic activation and inhibition of the two arms, commonly referred to as dual innervation, is required to maintain systemic homeostasis. With the heart for example, autonomic stimulation could either increase heart rate (excitatory effect) or decrease heart rate (inhibitory effect). Autonomic neurons (ANs) have been incorporated into co-culture experiments to model innervation, namely with cardiomyocytes (CMs) [(3), (14), (26), (30), (31), (37), (42), (43), (44)]. Researchers have explored innervating additional tissues reviewed in [(7)] such as pancreas [(12), (36)], salivary glands [(17)], and hepatocytes [(5)]. Although, cardiac innervation is the most established field thus far. Cardiac innervation initially contained only primary animal cells [(31)], but species differences between animals and humans warranted cardiac innervation models with human induced pluripotent stem cells (iPSCs).

Xeno models subsequently developed incorporated either human-derived SNs or human-derived CMs to study cardiac innervation [(3), (26), (30), (37)]. As interest particularly in human cardiac innervation increased, more of an emphasis was placed on engineered heart tissues (EHTs) made of only human iPSCs [(14), (30), (42), (43), (44)]. These studies have successfully established platforms for microfluidic co-cultures with neurons and significantly modulated the beat rate of CMs through neural stimulation. Unfortunately, there is no standardized stage of development to culture ANs with CMs, and co-cultures generally were investigated with one temporal endpoint vs intermediate timepoints throughout co-culture.

In addition, the protocols to derive CMs for EHTs are very robust, with minimal deviation from the Wnt modulation approach [(28)]. On the contrary, for AN derivations, there is variation in the following parameters: initial seeding density for differentiation, the caudalization approach for neural crest cells (NCCs) [(20), (30)], and the concentration of BMP-4 to commit NCCs to the autonomic lineage [(9), (20), (30)]. Therefore, these aspects of AN differentiation were optimized during protocol development. This paper aims to first identify the optimal range and combination of these parameters for robust human iPSC-AN differentiation. Then establish a multi-point co-culture with ANs and CMs to investigate imparted bi-directional crosstalk *in vitro*.

## 2. RESULTS

### 2.1 Axon Elongation of Autonomic Neurons and Phox2B Co-localization in Neuronal Clusters

Previous reports of 2D peripheral neuron differentiations used an initial cell seeding density of 20,000 cells/cm^2^ (20k) with 2-3 days of culture before initiating the differentiation [(3), (30)]. However, a systematic evaluation of the effect of cell seeding density on differentiation efficiency has not yet been conducted. Here, ANs were differentiated from human iPSCs using initial seeding densities of 5k, 10k, 20k, 35k, and 100k. Day 10 (D10) of differentiation was examined because it developmentally represents the sympathoadrenal progenitor stage, with commitment to the autonomic lineage (Phox2B+). At D10, axon elongation was observed in all cell densities. 35k contained the longest projections (p < 0.0001 **Figure 1B**) and 100k had a negligible number of elongated axons. At D19, all cell densities formed a dense projection network with shorter axons (**Figure 1A & 1B**). Segmented neurons had the same average number of projections. Neuronal clusters (white triangles) were also observed at D19 in all densities (**Figure 1A**). Phox2B was sparsely expressed at D10 (**Figure 1A**) but significantly increased at D19 in the intermediate seeding densities 10k (p < 0.001 **Figure 1B**), 20k (p < 0.001 **Figure 1B**), and 35k (p < 0.01 **Figure 1B**). Phox2B localized in NF+ clusters and was abundantly expressed in 20k (58%) and 35k (46%). Phox2B expression was significantly higher in 20k compared to 10k (p < 0.05 **Figure 1C**) and 100k (p < 0.05 **Figure** 1C). Therefore, 20k seeding density was selected to optimize for the AN population (NF+ & Phox2B+).

**Figure 1:**
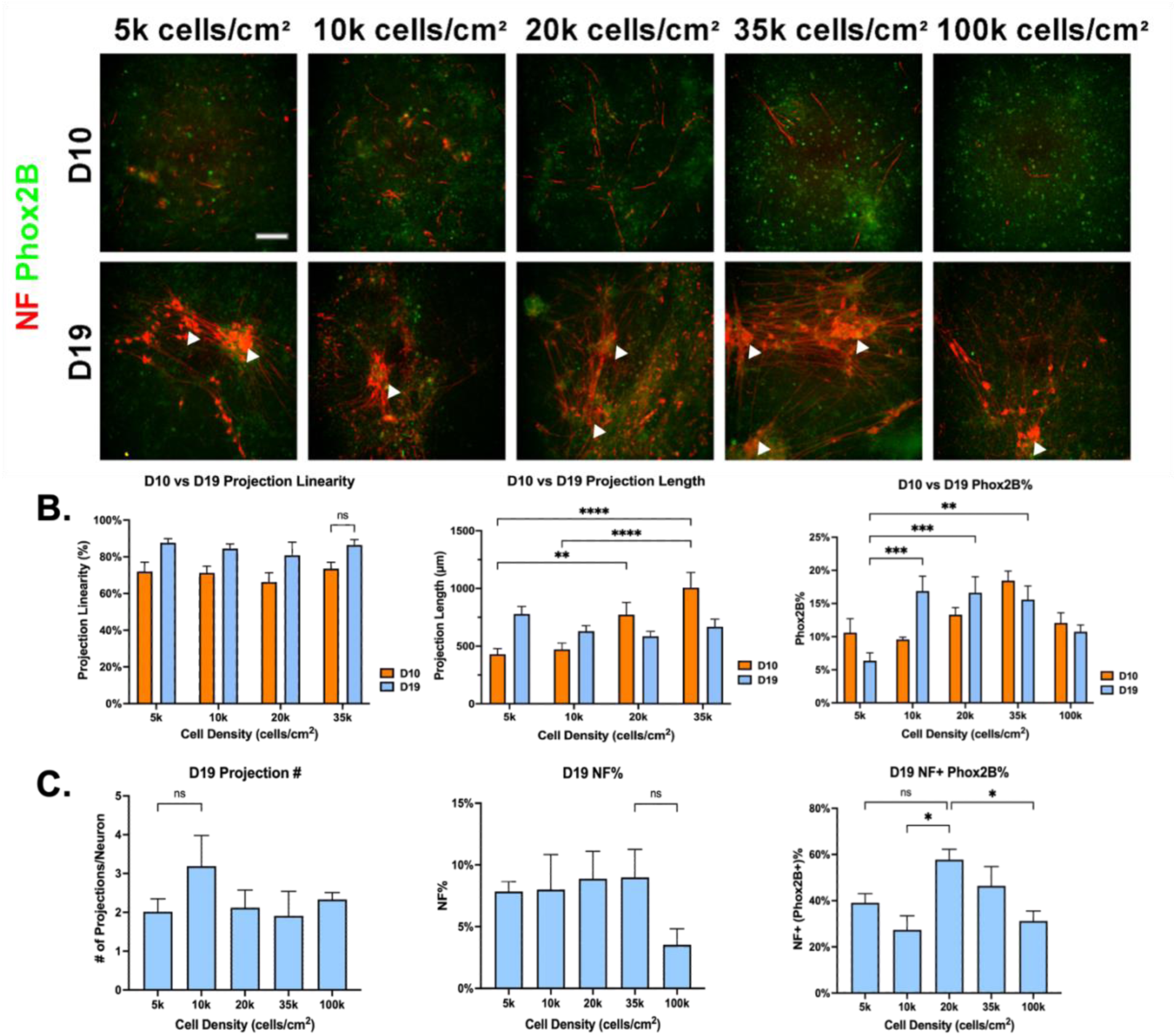
Initial seeding density of iPSCs affects iPSC-AN differentiation efficiency. **(A)** Representative immunofluorescent images of D10 NCC and D19 AN differentiated with initial seeding densities: 5k, 10k, 20k, 35k, and 100k (cells/cm^2^). Neuronal processes were stained with neurofilament (NF) (red), and AN/NCC derivatives were identified with Phox2B (green). Scale bar = 200 μm. **(B)** Statistical analysis of neuronal projection linearity (2-way ANOVA Sidak), neuronal projection length (2-way ANOVA Tukey), and D10 vs D19 Phox2B (2-way ANOVA Tukey). \*\**p* < 0.01, \*\*\**p* < 0.001, \*\*\*\**p* < 0.0001. *n* = 8. **(C)** Statistical analysis of neuronal projection # (1-way ANOVA Tukey), NF% (1-way ANOVA Tukey), and NF/Phox2B co-expression (1-way ANOVA Tukey). \**p* < 0.05. *n* = 8.

### 2.2 Increased BMP-4 Concentrations Enhances Autonomic Lineage Commitment

The BMP signaling molecule family plays a large role in neuronal development throughout the gestation cycle. BMP-4 and BMP-7 are expressed in the dorsal aorta and stimulate autonomic adrenergic differentiation of NCCs *in vivo* [(35)]. To recapitulate this stage in development, BMP-4 was added in the iPSC-AN protocol at D8. To optimize the effects of BMP-4, concentrations of 0, 5, 10, 25, and 50 ng/mL were evaluated after using 20k cells/cm^2^ initial cell seeding density.

On D10, populations of autonomic precursors were indistinguishable (**Figure 2A**) across all groups, with about 10% Phox2B+ expression and neurofilament (NF) expression. By D19, there was a dose-dependent increase of Phox2B in response to BMP-4 (**Figure 2B**). Phox2B expression was significantly increased at 25 ng/mL (p < 0.05) and 50 ng/mL (p < 0.01) (**Figure 2B**). NF expression also increased at higher BMP-4 concentrations with 25 ng/mL showing an increased trend of NF expression, and at 50 ng/mL significantly increased expression of NF (p < 0.05) (**Figure 2B**). At 25 ng/mL and 50 ng/mL there was comparable expression NF expression, 15.85% vs 16.22% respectively. Due to comparable percentages of NF+ & Phox2B+ cells at 25 and 50 ng/mL of BMP-4, 25 ng/mL was selected as the concentration to continue with.

**Figure 2:**
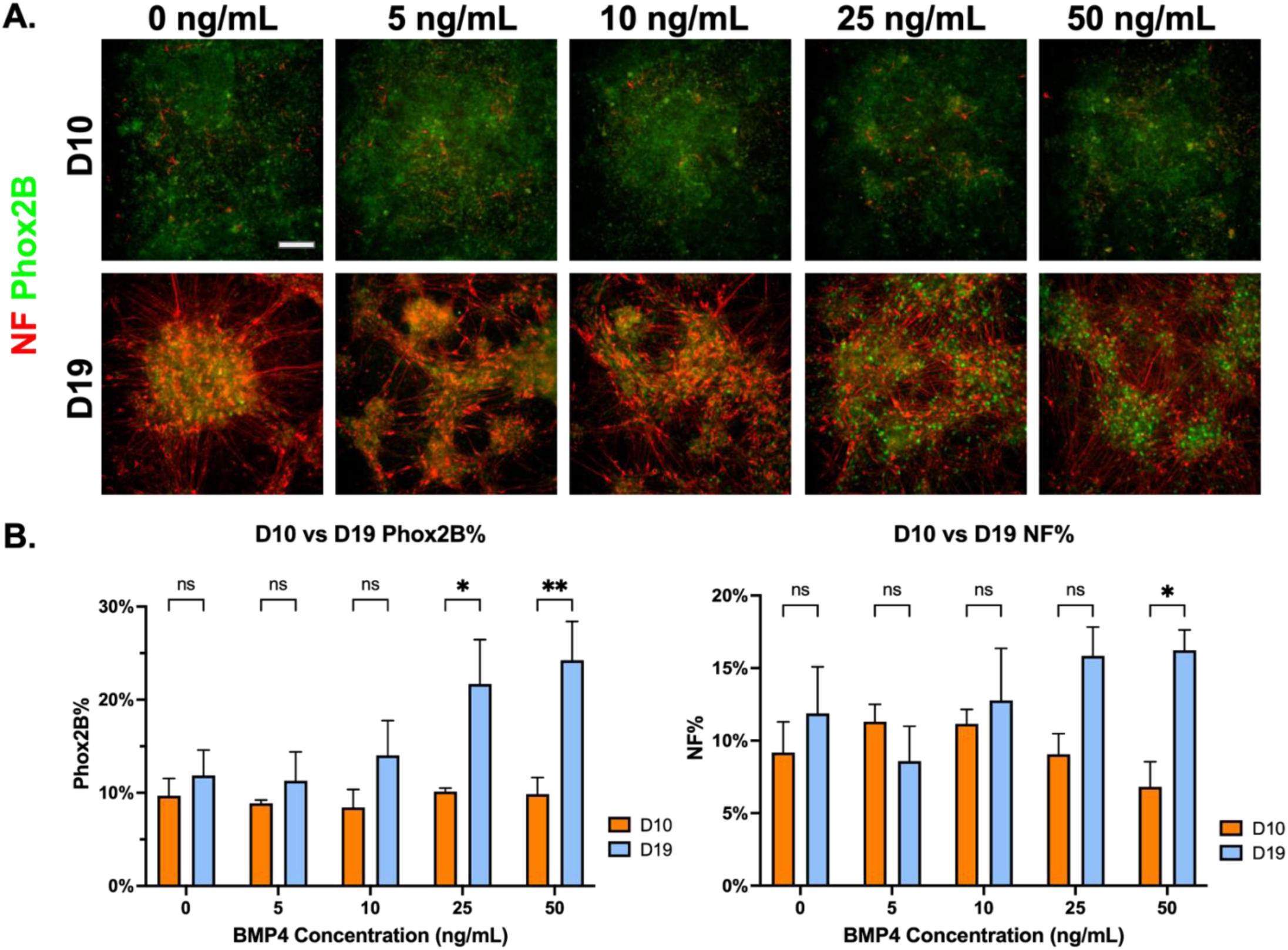
Higher BMP-4 concentrations increased differentiation efficiency. **(A)** Representative immunofluorescent images of D10 NCCs and D19 ANs differentiated with a range of BMP-4 concentrations. Neuronal processes were stained with neurofilament (NF) (red), and ANs/NCC derivatives were identified with Phox2B (green). Scale bar = 200 μm. **(B)** Statistical analysis of Phox2B% (2-way ANOVA Sidak) and NF% (2-way ANOVA Sidak). \**p* < 0.05, \*\**p* < 0.01. *n* = 8.

### 2.3 Neural Crest Cell Caudalization Diminished at Higher Retinoic Acid Concentrations

During iPSC differentiation towards the autonomic lineage, cells pass through a brief temporal window of multipotency in progenitors called neural crest cells (NCCs) [(20)]. To recapitulate this shift *in vitro*, others have used defined timing retinoic acid (RA) as a caudalizing factor [(20)], yet optimal RA concentrations were previously unexplored. To evaluate caudalization efficiency, a broad RA concentration range of 0, 0.1, 0.5, 1, and 5 μM was selected, and D6/D10 were designated as timepoints. Adopted from the manuscript, RA was added at D2 and maintained to D10. Phox2B was characterized again since NCCs maintain Phox2B expression during commitment to the autonomic lineage [(20)]. Sox10 expression, observed in migrating NCCs, was evaluated to identify cells that committed to the autonomic lineage after BMP signaling [(20)].

Higher concentrations of RA decreased Phox2B expression. D10 Phox2B expression was less than D6 for all concentrations except 0 μM and 0.1 μM of RA. Notably, 1 μM of RA compared to 0.1 μM decreased Phox2B expression by ∼10% (**Figure 3B**). Phox2B expression significantly decreased at 5 μM of RA compared to no RA (p < 0.01 **Figure 3B**) and 0.1 μM of RA (p < 0.01 **Figure 3B**). Although no concentration of RA improved Phox2B expression, RA enhanced caudalization of Sox10+ NCCs (**Figure 3B**). At D6 there was comparable Sox10 expression in 0 μM vs 0.1 μM of RA, but at D10, Sox10 expression significantly increased at 0.1 μM of RA. Sox10 expression for 0.1 μM of RA was significantly higher than 0 μM & 0.5 μM (p < 0.05) and 1 μM & 5 μM (p < 0.01) of RA (**Figure 3B**). To retain the expanded Sox10 population, RA concentration was reduced from 1 μM to 0.1 μM.

**Figure 3:**
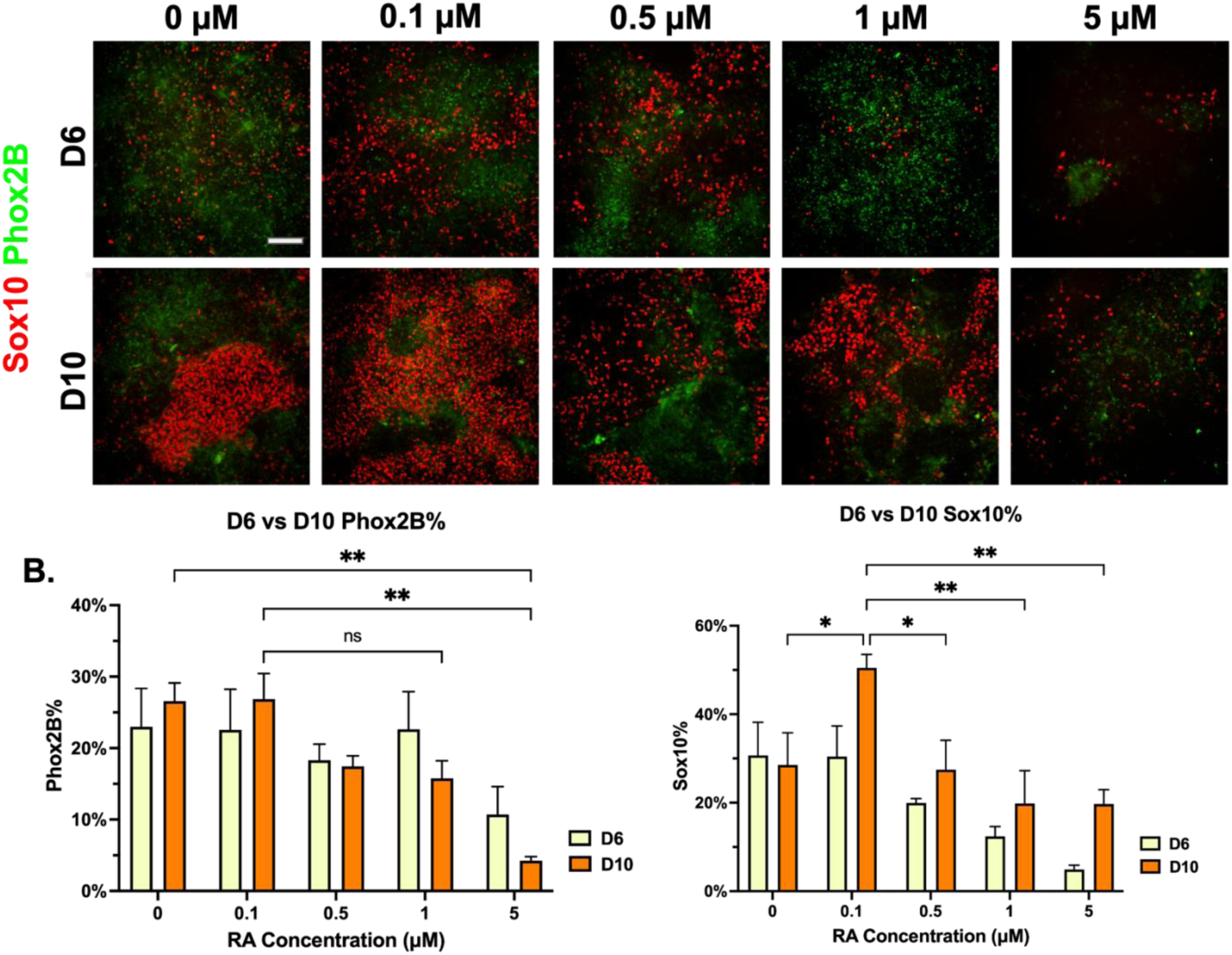
RA diminished caudalization at higher concentrations. **(A)** Representative immunofluorescent images of D6 and D10 NCC with a range of RA concentrations. NCCs committed to the autonomic lineage were identified with Phox2B (green), and migratory NCCs were stained with SOX10 (red). Scale bar = 200 μm. **(B)** Statistical analysis of Phox2B% (2-way ANOVA Tukey) and SOX10% (2-way ANOVA Tukey). \**p* < 0.05, \*\**p* < 0.01. *n* = 8.

### 2.4 Optimized Protocol for Autonomic Neuron Differentiation

The goal of this study was to recapitulate AN development with small molecules and growth factors *in vitro*. Then to increase the differentiation efficiency, parameters of the protocol such as initial seeding density, BMP-4 and RA concentrations were optimized (**Figure 4A**). All aspects of AN development, including maturation, were aligned with AN development *in vivo.* Therefore, nerve growth factor (NGF) and glial-derived neurotrophic factor (GDNF) were included in the protocol as neurotrophic factors (NTFs) for TH+ and ChAT+ AN survival (**Figure 4A**) [(42)]. However, brain-derived neurotrophic factor (BDNF), another NTF typically used *in vitro* for SN maturation, was removed from the cocktail. Instead, BDNF was replaced with neurotrophin-3 (NT-3) because *in vivo,* NT-3 promotes axon growth and survival of developing ANs before they commit to either a TH+ or ChAT+ fate [(24), (42)]. Using the optimized protocol, Sox10%, Phox2B%, and NF% were characterized at key stages of the differentiation protocol: D5, D10, D14, and D19.

**Figure 4:**
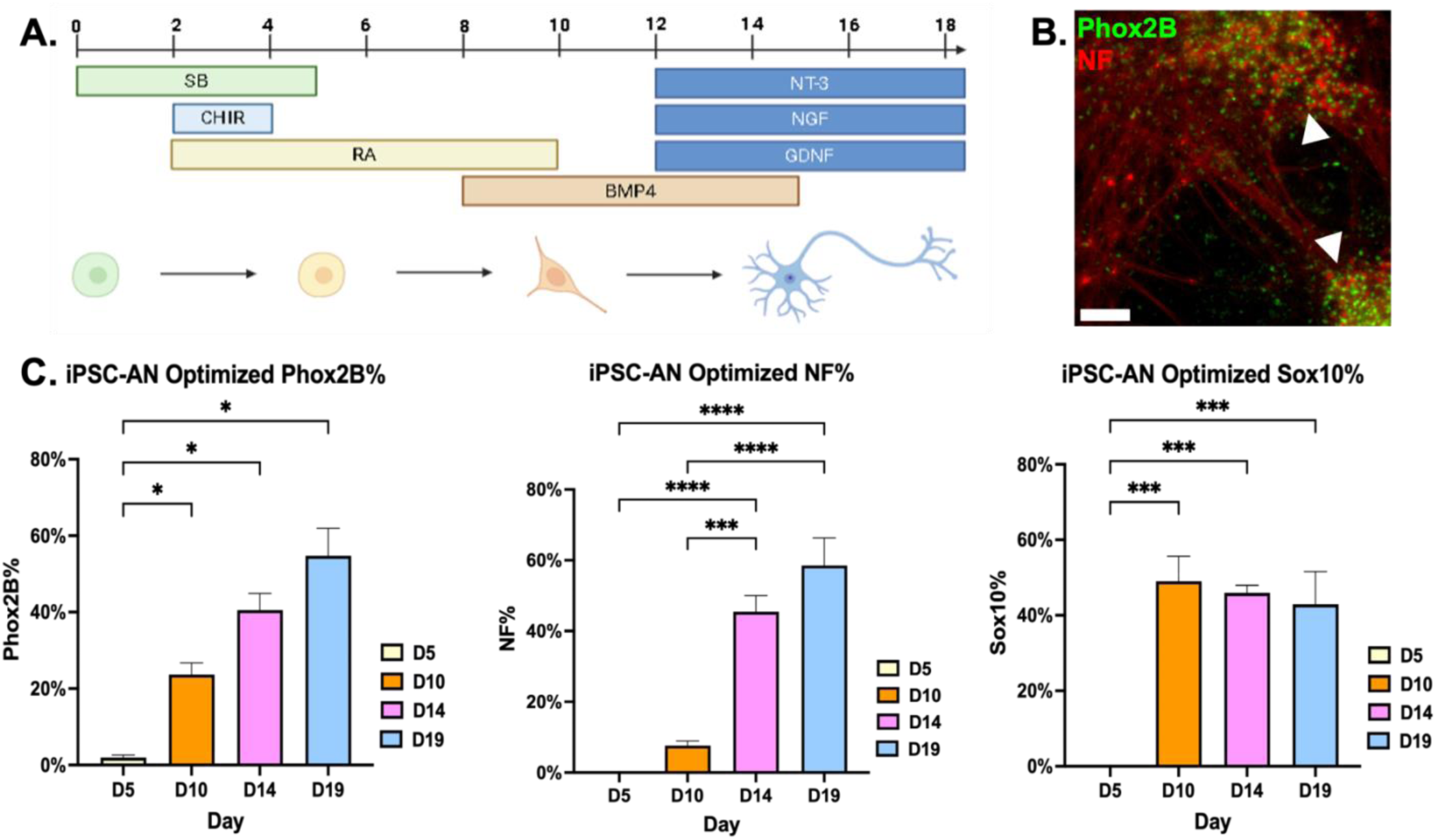
iPSC-AN differentiation mimics embryonic development in the neural tube. **(A)** Timeline for iPSC-AN differentiation. **(B)** Representative immunofluorescent image of D34 iPSC-AN differentiated with the optimized parameters. Neuronal processes were stained with neurofilament (NF, red), and iPSC-ANs were identified with transcription factor Phox2B (green). Scale bar = 100 μm. **(C)** Statistical analysis of Phox2B% (Welch 1-way ANOVA Dunnett T3), NF% (1-way ANOVA Tukey), and SOX10% (Welch 1-way ANOVA Dunnett T3). \**p* < 0.05, \*\*\**p* < 0.001, \*\*\*\**p* < 0.0001. *n =* 8.

At D5, there was negligible Phox2B expression, no quantifiable NF expression, and <1% Sox10 expression (**Figure 4C**). Before NTF signaling on D10, there was a significant increase in Phox2B (p < 0.05 **Figure 4C**). Also, there was a small population of NF+ cells, and abundant Sox10+ expression (p < 0.001 **Figure 4C**). At D14, Phox2B expression increased (p < 0.05 **Figure 4C**), and significantly more NF+ cells were identified compared to D5 (p < 0.0001 **Figure 4C**) and compared to D10 (p < 0.001 **Figure 4C**). Although ANs are not Sox10+, there was strong expression at D14 as well (p < 0.001 **Figure 4C**). At D19, Phox2B (p < 0.05 **Figure 4C**), NF (p < 0.0001 **Figure 4C**), and Sox10 (p < 0.001 **Figure 4C**) retained strong expression. ANs (Phox2B+/NF+) during the first week of NTF signaling (D12-D19) initially migrated, and after 3 weeks of maturation (D33+) self-assembled into large clusters (white triangles **Figure 4B**). Collectively, an initial seeding density of 20k, RA concentration of 0.1 μM, and BMP-4 concentration of 25 ng/mL increased the AN differentiated efficiency by ∼40%.

### 2.5 Autonomic Neuron Synthesize Neurotransmitters after Prolonged Culture

In the peripheral nervous system, ANs express the enzymes tyrosine hydroxylase (TH) or choline acetyltransferase (ChAT) which are needed to synthesize and package neurotransmitters for adrenergic or cholinergic signaling [(30), (43)]. Temporally during development ANs do not synthesize neurotransmitters immediately after expressing Phox2B/NF [(25), (42)], but rather require further maturation for either TH or ChAT production. Therefore, ANs were maintained for up to 50 days at either 50k cells/cm^2^ or 150k cells/cm^2^ to evaluate their TH and ChAT expression.

In the 50k/cm^2^ density initial migration of neurons into clusters was observed at D22 (white triangles), ganglion-like neuronal clusters formed at D50 (white triangles, **Figure 5**), and distinct (MAP2+/NF+) nerve tracts increased in thickness between D22 and D50. Projections in 50k remained spatially restricted to other neuronal clusters (**Figure 5**) and mixed expression of TH+ and ChAT+ cells were observed in the clusters of the 50k group (**Figure 5**). In the 150k cells/cm^2^ group, neurons at D22 formed loose circular neuronal clusters (white triangles, **Figure 5**), and by D50, the neuronal clusters were larger (white triangles) with less of a defined shape compared to the lower density group (**Figure 5**). Additionally, the neuronal projections (MAP2+/NF+) in the 150k group branched extensively by D50, covering most of the surface (**Figure 5**). Also, by D50, neuronal clusters at 150k had strong TH+ expression, and faint ChAT+ (**Figure 5**), suggesting a greater presence of adrenergic neurons. Together this shows that prolonged AN culture generated populations with both excitatory and inhibitory neurotransmitter expression.

**Figure 5:**
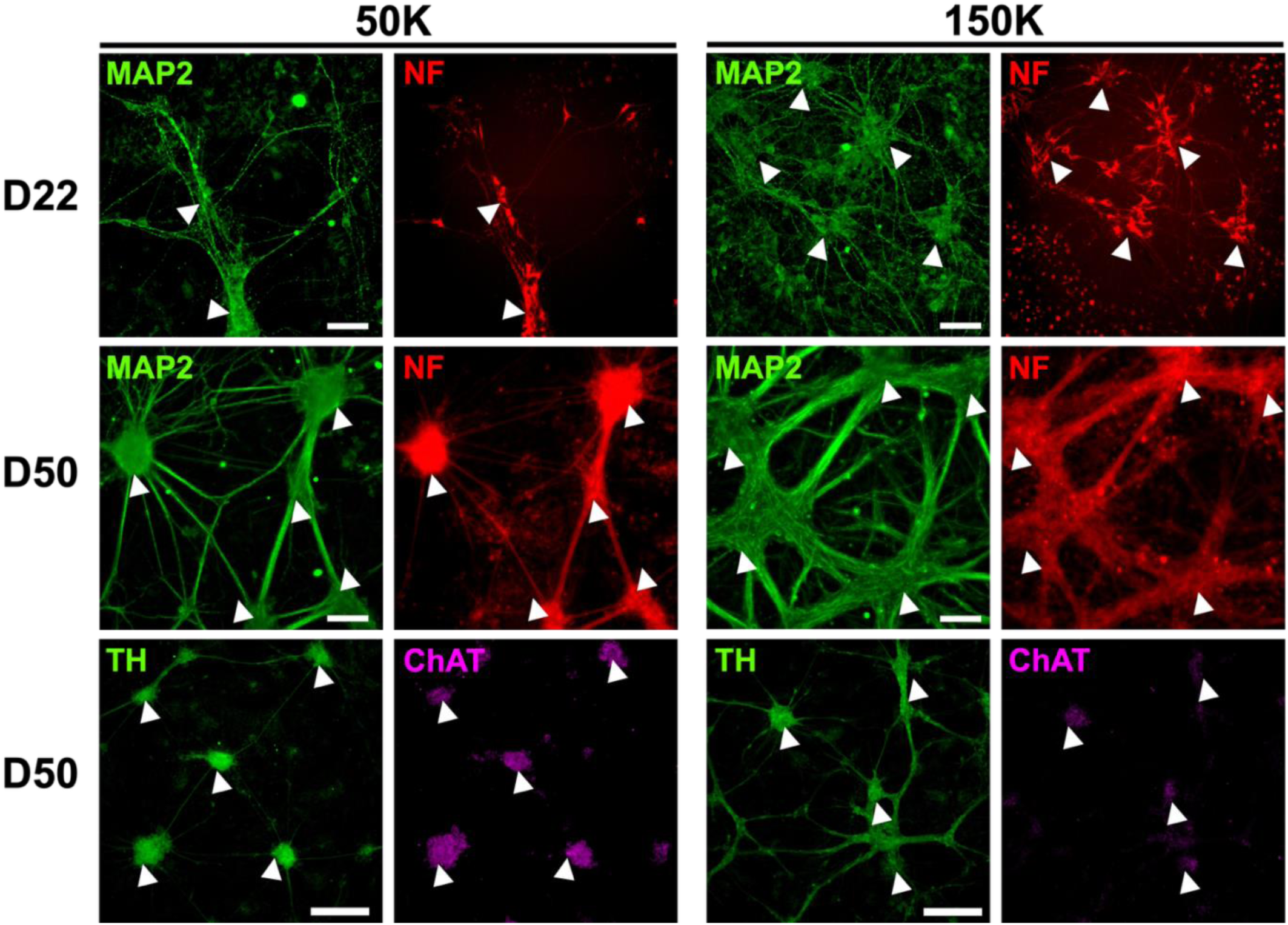
ANs self-assembled into ganglion-like clusters (white triangles) that initiate at D22 and can be clearly identified by D50. Clusters were observed with MAP2 (green) and neurofilament (NF) (red) when AN were replated at both 50K and 150K cells/cm^2^. Clusters from 50k and 150k density contain a mix of excitatory (TH+) (green) and inhibitory (ChAT+) (magenta) ANs. Scale bar = 100 μm for rows 1 and 2. Scale bar = 250 μm for row 3.

### 2.6 Autonomic Neurons Exhibited Functionality After 14 Days in Co-culture

After optimizing the differentiation protocol ANs were combined in multicellular models with cardiomyocytes (CMs) and cardiac fibroblasts (CFs) to evaluate their role on cardiac cells. To establish this co-culture experiment iPSC-CMs, iPSC-ANs, and CFs were maintained for 28 days (DCC28 = 28 days of co-culture). After DCC7 calcium flux was recorded every 3-4 days, and cultures were stained after 7/14/28 days (DCC7/DCC14/DCC28).

CMs did not have distinct changes in morphology between the co-culture groups (**Figure 6A**). Generally, after plating at D51 to initiate the experiment CMs formed monolayers and resumed contraction within the first week (DCC7). The beat rate of CMs in monoculture increased from 48 BPM at DCC10 to 70 BPM by DCC28. At DCC10, both the CM+CF and CM+ contracted at lower beat rates (p < 0.0001 **Figure 6B**). By DCC28, there were comparable contraction rates between CM only and CM+CF. Surprisingly after DCC21, CMs co-cultured with ANs contracted slower (p < 0.001 **Figure 6B**). At DCC28 CMs co-cultured with ANs continued to contract slower than CM monocultures (p < 0.0001 **Figure 6B**) and CMs co-cultured with CFs (p < 0.05 **Figure 6B**).

**Figure 6:**
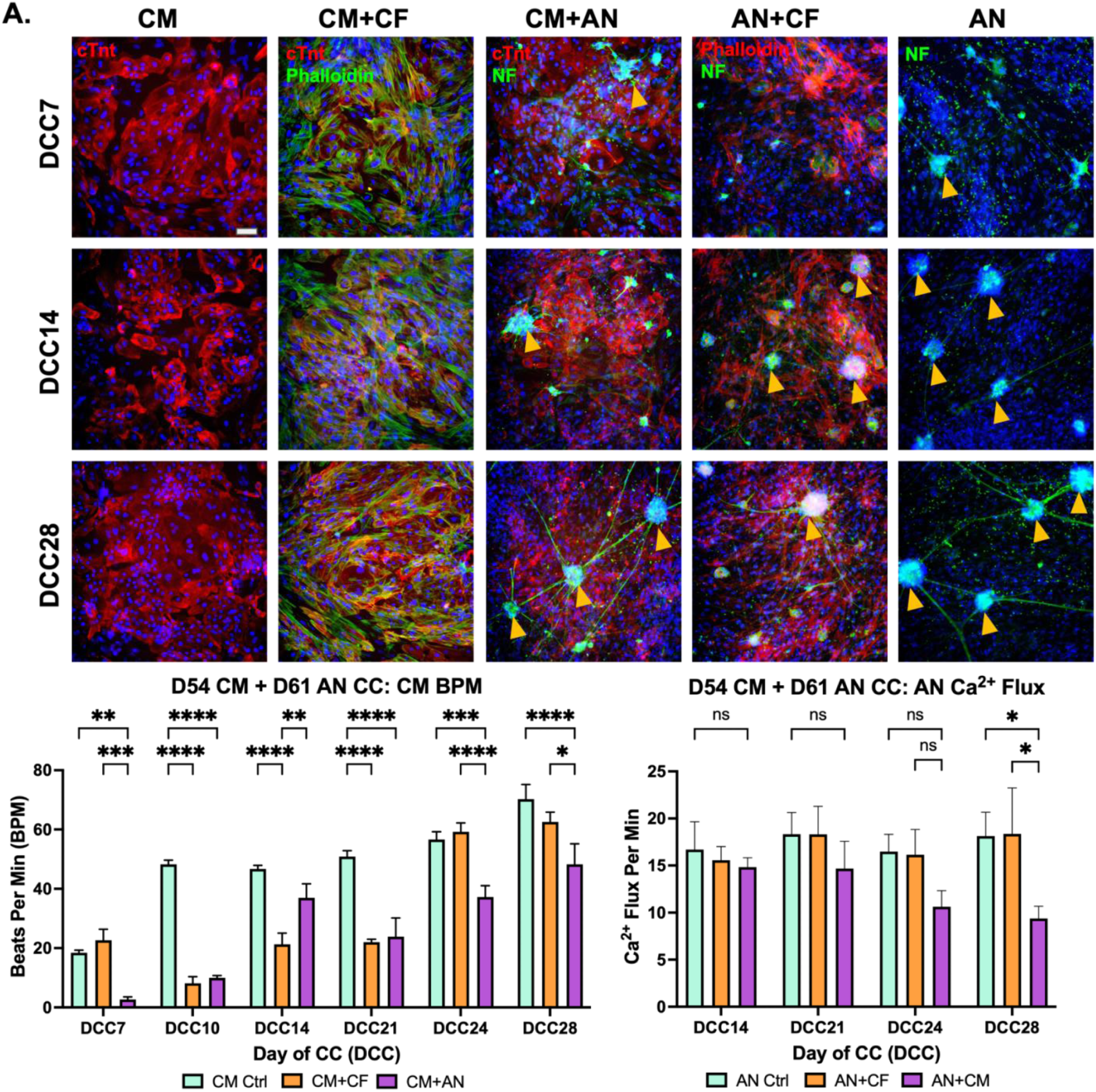
IPSC-CM and iPSC-AN impart bi-directional changes in function during co-culture. **(A)** Representative DCC7, DCC14, and DCC28 immunofluorescent images of ANs and CMs in monoculture, ANs and CMs in co-culture, and ANs and CMs in co-culture with CFs. Cardiac troponin T (cTnT) (red) identified CMs, and NF (green) identified ANs. Scale bar = 250 μm. **(B)** Statistical analysis of CM BPM (2-way ANOVA Tukey) and AN Ca^2+^ flux (2-way ANOVA Tukey). \**p* < 0.05, \*\**p* < 0.01, \*\*\**p* < 0.001, \*\*\*\**p* < 0.0001. *n* = 8.

Plated D61 ANs formed neuronal clusters (orange triangles **Figure 6A**) in all culture conditions after 14 days (DCC14; **Figure 6A**). Tight compact projections were observed predominately in ANs co-cultures with CMs and ANs monocultures. ANs processes in CF co-cultures were loosely dispersed. To identify correlations between CMs and ANs the AN flux response was quantified. At DCC14, D75 ANs exhibited Ca^2+^ flux activity across all conditions. The AN flux rate/min ranged between 10-20 flux events/min. Initially AN Ca^2+^ flux rate did not change in any condition (**Figure 6B**). After 3-weeks (DCC21), the flux rate of ANs co-cultured with CMs notably decreased (**Figure 6B**). At DCC28, the flux rate of ANs co-cultured with CMs significantly decreased compared to AN monoculture (p < 0.05 **Figure 6B**) and ANs co-cultured with CFs (p < 0.05 **Figure 6B**).

## 3. DISCUSSION

### 3.1 Retinoic Acid Differentiated Primarily Phox2B+ Autonomic Neurons

ANs have emerged as one potential factor to promote CM maturation in vitro. After co-culture with rodent SNs, CMs exhibited more organized sarcomeres which promotes stronger contraction [(26)]. Notably, CMs co-cultured with SNs only had superior sarcomere morphology compared to CMs co-cultured with SNs, epicardial cells, and endothelial cells [(26)]. Since SNs are subset of ANs, it is important to now develop human ANs to promote human CM maturation.

By recapitulating human neuronal development, we differentiated an AN population from iPSCs. Under optimized parameters the neuronal clusters contained abundant Phox2B+ neurons. The AN efficiency in this study (NF+/Phox2B+) was ∼55%, suggesting that there are peripheral neurons (NF+/Phox2B-) besides autonomic. Characterizing alternative neurons like sensory, enteric, and motor was outside of the scope of this paper. Robust expression at D19 of Phox2B and Sox10 (**Figure 4C**) in the iPSC-AN protocol suggests 2 dominant populations compared to a primarily Phox2B+ enriched NF population [(30), (43)]. For future refinement of this protocol, purification at D8 for Sox10+ before BMP-4 signaling or purification at D12 for Phox2B+ could further enhance directed differentiation to the desired autonomic profile.

Formulation of the protocol described in this paper was inspired by developmental cues and previously published work using RA for caudalization [(20)], BMP-4 signaling to promote AN lineage commitment [(43)], and substitution of brain-derived neurotrophic factor with neurotrophin-3 (NT-3) for AN maturation [(42)] (**Figure 4A**). Neuronal conversion with higher initial seeding densities like 35k and 100k were unreliable as 33% of D19 replicates yielded negligible neuronal cells (< 5% NF+). The highest neural commitment at 20k is a significant observation because the expansion period for this protocol is 1d compared to 3d expansion recommended at the same initial seeding density [(30), (43)]. The reduced cell expansion time described in this paper could be attributed to the SMAD inhibition. This protocol only used transforming growth factor-β inhibition compared to transforming growth factor-β and BMP SMAD inhibition typically found in protocols with longer preculture expansion windows [(30), (43)].

### 3.2 Higher BMP-4 Concentrations Enhance Phox2B Expression in Human Neural Crest Cells

As NCCs migrate towards the dorsal aorta *in vivo* BMP-4 and BMP-7 drive autonomic commitment through Phox2B expression [(21), (35)]. To recapitulate this developmental process BMP-4 was added at D8, after 6 days of caudalization into NCCs. The concentration range used for BMP-4 optimization was inspired by a NCC differentiation in avian embryonic cells where the highest level of TH, an adrenergic neurotransmitter downstream of Phox2B [(20), (21)], was observed at 10 ng/mL exposure to BMP-4 [(35)]. While 10ng/mL of BMP-4 has also been used in 2D human SN differentiations [(30), (43)], higher BMP-4 concentrations of 25-50 ng/mL increased the expression of Phox2B expression in this protocol. Typically, 3D differentiation protocols have reported using BMP-4 concentrations higher than 25 ng/mL [(25), (42)], but that concentration also worked best in this described protocol. One possible reason for this could be changes in the BMP-4 saturation curve due to the lack of initial SMAD inhibition and downstream BMP signaling, supported by the fact that Phox2B was also detected without BMP-4 treatment (**Figure 2A**).

Previous studies suggest that both BMP-4 concentration and the onset of signaling effects autonomic lineage commitment. In this protocol NCCs were treated with BMP-4 on D8, which is 2 days after expressing NCC marker Sox10. Future studies could also examine the effect of the BMP exposure temporal window on both autonomic and adrenergic expression.

### 3.3 Autonomic Neuron Differentiation Depends on a Lower Retinoic Acid Concentration

There are two main approaches in 2D to recapitulate caudalization into NCCs throughout published literature; 1) 3 small molecule inhibition, combined FGF inhibition, GSK 3 inhibition, and Notch inhibition [(30), (43)] and 2) combined GSK 3 inhibition and RA signaling [(20)]. Contrary to the RA manuscript [(20)] that caudalized from D0-D10 with CHIR99021, in our protocol, CHIR signaling was reduced to D0-D2. Although the RA protocol [(20)] reported success at 1 μM of RA, in our protocol 1 μM of RA was detrimental to D10 Phox2B expression. Surprisingly at D10, differentiating ANs with 0.1 μM of RA instead of 1 μM of RA was more efficient for both Phox2B and Sox10 D10 expression. There have been other studies that highlight the importance of exposure window of RA for caudalization of vagal NCCs [(9)], but the onset of exposure is varied across literature making direct comparisons difficult. Future studies could focus on both the onset and duration of exposure of RA to fully grasp the impact on caudalization.

### 3.4 Autonomic Neurons Migrated and Formed Ganglion-like Clusters at Lower Replate Densities

ANs derived *in vitro* behaved similarly to neurons *in vivo* by exhibiting high motility and axon elongation during the first week of maturation (**Figure 6A**). Prior to innervating target tissue *in vivo* ANs cluster and form signal relay centers called ganglions [(8), (15), (21)]. After AN somas cluster into a ganglion tissue, individual projections retract and consolidate into several large projections to innervate targets and communicate with other ganglion [(8), (15), (21)]. This coordinated behavior improves the synchronicity and modulation strength of neurons, which is needed to maintain homeostasis *in vivo* [(8), (11), (15), (21)]. Autonomic ganglion *in vivo* can vary in size from <50, to hundreds, and thousands of ANs per ganglion [(8), (15), (21)]. In SNs and PSNs previously differentiated *in vitro* derived neurons clustered between D24-D40 during the maturation stage into ganglion-like clusters [(30), (42), (43), (45), (46)]. After D19 in our protocol, ANs also self-assembled into clusters *in vitro*. Additionally, individual projections consolidated into larger projections, which aligns with *in vivo* developmental behavior [(8), (15), (21)].

Consistent with the re-plate study in this manuscript, another group also identified mixed TH+/ChAT+ ANs at 50k cells/cm^2^, and primarily TH+ at a higher replate density of 200k cells/cm^2^ [(42)]. Similar results, although not to the same extent, were observed in our studies with 50k cells/cm^2^ showing a mix of TH+/ChAT+ cells, and 150k cells/cm^2^ expressing greater amounts of TH+ cells. Based on these observations [(42)], and our re-plate experiment of ANs, re-plate density can shift neurotransmitter expression (**Figure 5**). However, AN plasticity at different stages of maturation (D15 ANs vs D62 ANs) challenges the projection replate observations with D15 ANs at 50k/150k. After 35 days in culture, replated D50 ANs projections in monoculture radiated extensively (**Figure 5**). Although at DCC28, D90 ANs projections in monoculture were compact (**Figure 6A**). Therefore, AN stage of development could be more of a reliable parameter than replate density to predict projection morphology *in vitro*. Identifying these differences in AN projection morphology is particularly important for microfluidic co-culture experiments where ANs and CMs are separated [(3), (30), (37), (42), (44)]. Seeding microfluidic co-culture experiments with ANs that readily consolidate projections before innervating targets would complement the compartmentalized design of those tissue culture platforms.

Although AN neurotransmitters expression changes at different re-plate densities, there are no clear correlations between re-plate density and AN firing rate. D61 ANs in monoculture re-plated at 150k and ANs in co-culture with CFs re-plated at <u>60k</u> had the same average AN Ca^2+^ flux rate (**Figure 6B**). However, after DCC21, the AN flux rate significantly decreased in ANs replated at 60k in co-culture with CMs (**Figure 6B**). As co-cultures are established with many variables, this could be attributed to a combination of the additional cells or secreted extracellular matrix (ECM) in co-culture groups.

### 3.5 Autonomic Neurons Co-cultured with Cardiomyocytes Demonstrate Target Specificity

ANs modulate the function of multiple effector cells *in vivo* to maintain homeostasis, so multicellular models are important *in vitro* to demonstrate function. Dual innervation first involves the formation of synapses, then secretion/diffusion of neurotransmitters, and the effector cells changed response [(11)]. With the heart, TH+ sympathetic neurons secrete norepinephrine which will increase the beat rate of cardiomyocytes, and ChAT+ parasympathetic neurons secrete acetylcholine to slow it down. In this study, both TH and ChAT were observed in the optimized differentiation, suggesting a mix of both types of ANs. Neurocardiac tissues were generated *in vitro* by simply plating ANs with CMs, using cardiac fibroblasts as non-contractile controls. This study also measured multiple timepoints (7, 14, and 28 days of co-culture), providing more longitudinal information than single timepoint studies previously reported [(30), (31), (37), (42), (43)]. Based on a 90k CM to 60k AN (3:2) seeding ratio, mixed TH+/ChAT+ ANs were likely co-cultured with CMs and CFs (**Figure 6A**). ANs in CM co-culture primarily formed smaller ganglion-like spheroid clusters (orange triangles, **Figure 6A**) and established projection networks between 14-28 days of co-culture.

Although ANs were not stimulated there were changes in both CMs and ANs responses in the CM+AN co-culture group. First the AN migrated primarily on top of re-plated CMs (**Figure 6A**), in all CM+AN replicates (n=8). Next ANs formed a network with contracting CM regions (**Figure 6A**), projecting to either re-plated CMs or to another AN spheroid and leaving void regions of cTnT- & NF- in between (**Figure 6A**). Generally, D75+ ANs in co-culture after DCC14 with CMs had apparent projection specificity (**Figure 6A**). While D50+ ANs in monoculture (**Figure 5**) or earlier ANs stages (D14-D20) non-specifically distributed projections throughout the entire well (**Figure 2A**). Additionally, at DCC28 AN flux activity only decreased in co-cultures with CMs (**Figure 6B**). Since ANs *in vivo* consolidate projections during target innervation and general synapse formation, D75+ ANs compacted projections in co-culture suggests ongoing communication between the CM and AN population. ANs at earlier stages of maturation scavenge for NTFs (NT-3 and NGF) to survive [(8), (39)]. Individually dispersed or elongating projections correspond to the earlier stages of AN maturation. Finally, CMs consistently paced slower in co-culture with ANs. At DCC28 the CM+AN contraction rate (∼48 BPM), was significantly less than CMs monocultures (∼70 BPM) and CMs+CFs (∼62 BPM) (**Figure 6B**). Since CMs intrinsically pace slower as they mature from fetal to neonatal, future studies should directly measure cardiac repolarizing ion channels throughout co-culture experiments [(26)]. Therefore, the accumulated observations during co-culture could be contributed to the CM and AN crosstalk throughout the co-culture duration.

### 3.6 Constant Beat Rate in Cardiomyocyte Monocultures

In mature, adult myocardium, input from parasympathetic (ChAT) stimulation reduces CM contraction rate based on systemic demands [(11)]. After DCC28, there was suspected evidence of bi-directional imparted communication between cells in this system. Namely the introduction of ANs to CMs permanently attenuated the intrinsic CM contraction rate (**Figure 6B**). Co-culture with CFs only temporarily reduced CM contraction rate, and there were no reductions in CM monoculture contraction rates. Based on our AN re-plate characterization, there was a mix of excitatory (TH) and inhibitory (ChAT) ANs plated in co-culture with CMs. Consistent reductions in CM contraction rate suggest CMs potentially responded to inhibitory ANs. Although, we acknowledge as fetal CMs mature into neonatal and adult CMs, the intrinsic contraction gradually decreases [(27), (29)]. Prolonged culture is a documented method to promote CM maturation *in vitro* [(29)]. However, because CMs in monoculture and CMs in co-culture with ANs are aged-matched, we suspect reductions in CM contraction are mediated through interactions with plated ANs. Interesting follow up experiments as a result would be *varying* replate densities of ANs in co-cultures and comparing CM contraction rates [(42)].

### 3.7 Future Direction Glial Cell Purification for Cardiomyocytes Co-culture

While this study provides a critical first step in developing a reliable differentiation protocol for AN to be used in cardiac innervation, many questions remain in this space. First, the CMs in this study were co-cultured with a heterogeneous population of iPSC-ANs that contained both adrenergic (TH+) and cholinergic (ChAT+) neurons as well as some non-neuronal cell types (**Figure 4C/6A**). This heterogeneity potentially creates additional cell:cell and cell:ECM interactions that were not directly assessed here. Notably, there is Sox10 expression in the optimized protocol (**Figure 4C**), and when ANs were re-plated at 50k there were primarily Sox10+ cells adhered as a monolayer. If the Sox10+ population in the iPSC-AN protocol is glial, it could potentially coordinate compact projection network formation [(22)]. Defining a consistent role of the glial population is unclear because location of Sox10+ cells was not captured in co-culture immunohistochemistry characterization. Identification of the glial population derived from the optimized iPSC-AN protocol, and observation of its localization in the co-culture could provide insight into the role of Sox10+ cells in neurocardiac tissue formation. Furthermore, purifying different AN subtypes as well as CM populations will be important to develop a fully innervated cardiac tissue model in vitro [(26)].

## 4. CONCLUSION

Overall, we successfully differentiated and characterized ANs derived from human iPSCs. This iPSC-AN protocol yielded 2 dominant populations compared to a primarily enriched neuronal population. The persistent Sox10 expression suggests this additional population is glial, and initial assumptions are either Sox10+ schwann cells or Sox10+ satellite cells. Nevertheless, with the optimized parameters, characterization of Phox2B% and NF% improved by 30% and 40% respectively. Despite implementing a different caudalization strategy [(20)], the ANs derived from our protocol can co-culture with iPSC-CMs for several weeks (DCC28). Although CM beat rate was not modulated through elicited AN stimulation, additional observations such as CM/AN soma co-localization (**Figure 6A**), AN projection specificity (**Figure 6A**), decreased CM beat rate in CM+AN co-culture (**Figure 6B**), and decreased AN spheroid flux activity in co-culture with CMs (**Figure 6B**) suggests continuous crosstalk and imparted bi-directionality of formed neurocardiac tissues.

## ACKNOWLEDGEMENTS

This research was supported by NSF-CAREER-EBMS 2237898 (TAH), Binghamton ADL grant (TAH), and SUNY Binghamton Louis Stokes Alliance for Minority Participation (LSAMP) Bridge to Doctorate Fellowship (WT).

## 5. METHODS

### General Cell Culture

Human induced pluripotent stem cells (iPSCs) were cultured on tissue culture polystyrene (TCPS) plates coated for 24 hours with either 22.9 μg/cm^2^ or ∼2.9 μg/cm^2^ Geltrex (1:100) diluted in DMEM/F-12. Cell line used during these studies was WTC11 modified with GCaMP6f (GCaMP/CRISPRi). Cells were maintained at 37 °C, 5% CO_2_ in Essential 8 (Gibco). Once cultures reached 70-80% confluence, cells were enzymatically dissociated for 5 minutes with Accutase (Innovative Cell Technologies), incubated with 2x volume of phosphate buffer saline 1x, and subsequently centrifuged for 3 mins at 200 g. Cell pellets were lightly triturated, and resuspended in Essential 8 supplemented with 10 μM ROCK inhibitor (Y-27632, Selleck Chemicals). Cardiac fibroblasts (CF) were utilized between passages 4-6 and seeded directly on TCPS. CFs were maintained in CF Media prior to co-culture and enzymatically passaged with the same procedure as previously mentioned.

### Autonomic Neuron Differentiation

For differentiation into ANs, pluripotent cells were seeded on Matrigel or Geltrex-coated plates at 20,000 cells/cm^2^ in Essential 8 supplemented with 10 μM ROCK inhibitor (Y-27632, Selleck Chemicals). For a subset of experiments where seeding density was optimized, a range of initial seeding densities was selected: 5,000-100,000 cells/cm^2^. Briefly, cells were fed Essential 8 media for 1 day before starting the differentiation. On Day 0, the differentiation was initiated with Essential 6 (Gibco) supplemented with 10 μM SB431542 (Selleck Chemicals). On Day 2, Essential 6 medium was supplemented with 3 μM CHIR99021(StemCell Technologies) and between 0-5 μM Retinoic Acid (RA, Sigma-Aldrich) to begin caudalization. On Day 4, CHIR99021 was removed from the culture media. On Day 5, SB4321542 was removed from the culture media, and Essential 6 was only supplemented with 0-5 μM Retinoic Acid. On Day 8, Essential 6 was supplemented with 0-50 ng/mL bone morphogenetic protein 4 (BMP-4, PeproTech). On day 10, the base media for the differentiation was switched from Essential 6 to Neurobasal Complete media, composed of Neurobasal-A media (Gibco) supplemented with 1% GlutaMAX (Gibco), 1% N2 supplement (Gibco), and 2% B-27 supplement with insulin (B-27+, Gibco). On day 10, Neurobasal Complete was supplemented with 0-50 ng/mL BMP-4 and on day 12, Neurobasal Complete containing BMP-4 was also supplemented with 10 ng/mL nerve growth factor-β (NGF, MilliporeSigma), 10 mg/mL neurotrophin-3 (NT-3, MilliporeSigma), and 10 ng/mL glial cell line-derived neurotrophic factor (GDNF, MilliporeSigma). On Day 15, BMP-4 was removed, and cells were maintained with 50% media changes every 3 days. Neurons were dissociated for 10 min with Accutase and quenched with 2x volume of phosphate buffer saline 1x.

### Cardiomyocyte Differentiation

WTC11 modified GCaMP6f cell line was used to differentiate iPSC-derived CM as previously reported for co-culture experiments [(22)].

### Autonomic Neuron-Cardiomyocyte Co-culture

For co-culture initiation CMs were dissociated with trypsin for 15 minutes and quenched with 2x volume RPMI-1640x supplemented with 10% FBS. For all co-culture groups the total re-plate seeding density was 150,000 cells/cm^2^ and the following ratios were used: CM only, CM+CF (3:2), CM+AN (3:2), AN+CF (2:3), AN only. CMs were seeded one day before ANs and CFs. Co-cultures were fed every 3 days with 50% fresh **co-culture medium** (50-50 mix of RPMI-1640x & Neurobasal-A supplemented with 2% B-27 supplemented with insulin, 1% N2, 10 ng/mL NGF, 10 ng/mL NT-3, and 10 ng/mL GDNF). Co-culture plates were maintained up to 28 days (DCC28) and fixed for staining after 1/2/4 weeks (DCC7/DCC14/DCC28).

### Functional Co-culture Calcium Flux Analysis

The frequency of calcium flux activity (green fluorescence) in contracting CM regions (verified in brightfield) or within AN spheroid-clusters was directly correlated with action potential frequency. At each timepoint, 1000 frame fast time lapse videos (40 sec videos) were recorded from 4 regions of interest (ROI) and after calcium flux quantification was averaged into n =1 for statistical analysis. 1200+ contracting CMs and 90+ AN spheroid clusters were quantified with video microscopy. CMs were recorded at DCC7/10/14/21/24/28 and ANs were recorded at DCC10/14/21/28. 4 wells were selected for each co-culture condition n =4 (16 ROI recordings), and co-cultures were repeated to increase the sample size, n = 8 (32 ROI recordings). Recorded videos of CM flux activity were opened in FIJI to construct a contraction curve with the time series analyzer plugin. Conclusions such as, beats per minute (BPM) were also based on the number of flux events captured every 3-4 days (DCC3-DCC4). CM BPM were extracted automatically from the generated contraction curves, and AN Ca^2+^ flux rate was counted manually from recorded videos of AN spheroids.

### Immunocytochemistry

Cells were fixed in 4% paraformaldehyde for 20 minutes. Fixed cells were permeabilized with 0.1% Triton-X-100 (Sigma-Aldrich) for 15 minutes, blocked with 1.5% normal donkey serum (Sigma-Aldrich) for 1 hour and subsequently incubated at 4 °C with primary antibodies overnight; Phox2B (1:100; ab183741, Abcam), neurofilament medium chain (NF; 1:100; 2H3, DSHB), SRY-box transcription factor 10 (SOX10; 1:100; ab216020, Abcam), tyrosine hydroxylase (TH; 1:100; 22941, IMMUNOSTAR INC), choline acetyltransferase (ChAT; 1:100; AB144P, MilliporeSigma), microtubule-associated protein 2 (MAP2; 1:100; AB5622, MilliporeSigma), and cardiac troponin T (cTnT; 1:100; ab8295, Abcam). Cells were then incubated for 1 hour at room temperature with secondary antibodies; Alexa Fluor Plus 488 Donkey anti-Mouse (1:1000; A32766, Invitrogen), Alexa Fluor Plus 594 Donkey anti-Mouse (1:1000; A32744, Invitrogen), Alexa Fluor Plus 488 Donkey anti-Rabbit (1:1000; A32790, Invitrogen), Alexa Fluor Plus 594 Donkey anti-Rabbit (1:1000; A32754, Invitrogen), and Alexa Fluor Plus 647 Donkey anti-Goat (1:1000; A32849, Invitrogen). Cells were counterstained with Hoechst 33342 (1:2000; 62249, Invitrogen), and Alexa Fluor Plus 488 Phalloidin (1:50; A12379, Invitrogen) or Alexa Fluor Plus 594 Phalloidin (1:50; A12381, Invitrogen) for 20 minutes at room temperature. Stained cells were then imaged on a Nikon Eclipse Fluorescence Microscope.

### Immunohistochemistry Quantification

Transcription factor quantification was completed at D5/D6/D10/D14/D19. At each timepoint, for every group, 4 ROIs were captured then averaged into a single point. 2-3 wells per condition were imaged per experiment and repeated until there were 8 technical replicates. Merged images for each ROI were split by fluorescent channel and uploaded into FIJI to quantify Sox10, Phox2B, and NF with Stardist [(41)]. This plugin used a segmentation algorithm to count the # of positively stained cells on each fluorescent channel [(34)]. Each ROI that was quantified had fluorescent channels for transcription factors of interest (Sox10, Phox2B, and NF) and nuclear counterstain fluorescent channel (total # of cells). In each ROI the Sox10, Phox2B, or NF # of positive cells was divided by the total # of cells and expressed as a percentage. Immunohistochemistry images of NF+ cells were also processed using the Simple Neurite Tracing (SNT) plugin [(64)]. Each neurite was semi-automatically traced using a path-finding algorithm until all neurites and branched projections were accounted for. SNT traces were automatically measured to determine the projection length (cable length) and projection linearity. # of projections per neuron was counted manually. 4 ROIs were also used to determine 1 value for a well and repeated 8 times at D10/D19 for each initial seeding density. For SNT quantifications 250+ ANs were quantified per density at each timepoint.

### Statistical Analysis

Statistical analysis and visualization were performed in GraphPad (PRISM). 4 ROIs per well were collected and averaged together to represent a sample. 2-3 samples per condition were quantified after each experiment, and experiments were repeated to generate 8 samples for statistical analysis (n = 8). For co-culture experiments 4 ROIs were also recorded for every co-culture condition and timepoint. Wells on co-culture plates were imaged in a random order on each day of video acquisition. Each ROI contained either 15+ CMs or >1 AN spheroid. Multi-timepoint and multi-group comparisons were analyzed with 2-way ANOVA. Tukey post hoc was used to compare all groups at the same timepoint (**Figure 1B** center, right., **Figure 3B**, **Figure 6B**). Sidak post hoc was used to compare all timepoints within the same group (**Figure 1B** left, **Figure 2B**). Geisser-greenhouse correction was used to adjust the degrees of freedom and prevent false positives of longitudinally tracked wells (**Figure 6B**). In multi-timepoint 1 variable experiments, Welch 1-way ANOVA with Dunnett post hoc was used (**Figure 4C** left, right). Tukey post hoc was used instead for comparisons with no expression at a timepoint (**Figure 4C** center). Ordinary 1-way ANOVA with Tukey post hoc was used when comparing 1 variable (**Figure 1C**).

## Abbreviations

AN: Autonomic Neuron
ANOVA: Analysis of Variance
BPM: Beats Per Minute
BMP-4: Bone Morphogenic Protein 4
BDNF: Brain-Derived Neurotrophic Factor
CF: Cardiac Fibroblast
cTnT: Cardiac Troponin T
CM: Cardiomyocyte
D: Day
DCC: Day of Co-culture
ECM: Extracellular Matrix
EHT: Engineered Heart Tissue
GDNF: Glial-Derived Neurotrophic Factor
IPSC: Induced Pluripotent Stem Cell
MAP-2: Microtubule-Associated Protein 2
NGF: Nerve Growth Factor
NCC: Neural Crest Cell
NF: Neurofilament
NTF: Neurotrophic Factor
NT-3: Neurotrophin-3
Phox2B: Paired-like homeobox 2B
PSN: Parasympathetic Neuron
ROI: Region of Interest
RA: Retinoic Acid
Sox10: SRY-box high mobility group box gene 10
SN: Sympathetic Neuron
SNT: Simple Neurite Tracing
TCPS: Tissue culture Polystyrene

